# Surface Enhanced High Content Imaging: Added Insights from Directed Cell Phenotyping

**DOI:** 10.64898/2026.12.10.772950

**Authors:** Van K. Lam, Logan Kaler, Michael C. Robitaille, Jeff M. Byers, Joseph A. Christodoulides, Marc P. Raphael

## Abstract

High-content imaging (HCI) and image-based profiling approaches such as Cell Painting are valuable tools for characterizing compound effects. Conventional dose-response experiments measure the end-point response of one induced cell phenotype, even though numerous phenotypes may be relevant, especially with regards to cancer cell lines of high plasticity. Here we introduce Surface Enhanced High-Content Imaging (SE-HCI), a platform in which the microplate surface is engineered to direct cells into multiple reproducible phenotypic states before compound exposure. By functionalizing transparent, thin-film gold coated 96-well microplates with controlled surface densities of RGD (RGD) peptides we systematically modulate phenotype via integrin engagement tuning. This engineered biointerface based approach generates discrete morphological states, avoiding confounding off-target effects of solution-based chemical stimulants. As a proof-of-concept, MDA-MB-231 breast cancer cells were seeded atop cRGD functionalized surfaces and treated with two mechanistically distinct actin-regulatory inhibitors: SMIFH2 (a formin inhibitor) and CK-666 (an Arp2/3 complex inhibitor). Within 2 hours the RGD surfaces had directed cells into distinct and stable morphological states. Following treatment administration, both inhibitors produced distinct, phenotype-dependent response trajectories in the principal component morphological state space, demonstrating the enhanced feature space enabled by SE-HCI.

## 1. Introduction

Drug discovery and cell phenotyping research increasingly relies on high-throughput, high-content imaging (HCI) to characterize cellular responses to chemical perturbations.^1,2^ Image-based profiling approaches such as Cell Painting have demonstrated that rich morphological feature sets can distinguish many classes of compounds and have become valuable tools for phenotypic drug discovery, mechanism-of-action (MoA) prediction, and compound prioritization.^2–4^ Despite these advances, many compounds remain difficult to distinguish, particularly when they produce similar endpoint phenotypes despite acting through different molecular pathways. These observations suggest that the information content available from conventional HCI assays may not always be sufficient to fully resolve drug mechanisms or capture the diversity of biologically relevant compound responses.^5,6^

One way to broaden the scope of HCI information content is to first direct the cells into distinct, relevant phenotypes before introducing the treatment. If there is a phenotype-dependent response to treatment then the feature space “fingerprint” is significantly enhanced. The results are potentially even more informative if the phenotypic responses have varying time dependencies. Cancer cells are of particular interesting in this regard as they exhibit remarkable phenotypic plasticity which differ morphologically, dynamically and structurally as a function of microenvironment.^7–10^ Yet conventional dose-response experiments often measures an end-point response of only one microenvironmentally induced phenotype, even though numerous phenotypic subpopulations exist *in vivo*. This is in part due to the use of commercial tissue culture surfaces which make directing cell phenotypes via the surfaces difficult because they provide a single engineered surface (*e*.*g*. fibronectin coated, plasma treated) which is challenging to modify in a quantitative manner. Stimulants can be added to the media to direct phenotypes but confounding off-target effects are of concern.^11,12^ Surface adhesion tuning, in contrast, is well investigated in its ability to reproducibly regulate cell morphology, cytoskeletal organization, and signaling^13–16^. Systematically directing cellular phenotype in this way could therefore reveal phenotypic dependencies that remain hidden in conventional assays and potentially provide a more comprehensive assessment of drug efficacy and mechanism of action.

In this work we introduce Surface Enhanced High-Content Imaging (SE-HCI), a platform designed to deliberately engineer the extracellular microenvironment in a high-throughput format before performing image-based drug screening. By using transparent thin-film gold surfaces functionalized with precisely defined surface densities of adhesion peptides (RGD), we create engineered substrates that reproducibly direct adherent cells into distinct phenotypic states. Unlike conventional protein coatings, these surfaces are chemically well defined, spatially uniform at the cellular scale and calibrated, enabling systematic exploration of how controlled adhesion cues shape cell morphology and behavior.^13,16^ Varying the density of immobilized RGD modulates integrin engagement and downstream signaling pathways that regulate cytoskeletal organization and adhesion.^14^ Because these perturbations originate at the cell-material interface rather than through solution-based stimulants, the approach minimizes intracellular off-target effects that can confound pharmacological methods used to induce phenotypic changes.^11,12,17^ The resulting panel of engineered microenvironments provides a controlled means of exposing phenotypic plasticity across a range of adhesion states while remaining fully compatible with automated high-throughput workflows. By evaluating drug responses across multiple engineered phenotypes simultaneously, SE-HCI seeks to increase the information content available for phenotypic profiling and potentially improve discrimination between compounds exhibiting similar morphological signatures under conventional assay conditions.

From an AI/ML perspective, by increasing phenotypic diversity SE-HCI simultaneously expands the analytical feature space available to high-content imaging. Conventional HCI derives high-dimensional feature vectors that describe morphology, texture, intensity, and spatial organization for cells typically occupying a single phenotypic state. SE-HCI introduces an additional experimental dimension by measuring these feature vectors across a controlled continuum of engineered phenotypes. As a result, the relationships among phenotypes become measurable quantities in their own right. Geometric descriptors such as distances between phenotypic centroids, relative orientations of response trajectories, changes in covariance structure, and other manifold-level properties provide complementary information that cannot be obtained from a single-phenotype assay. These higher-order descriptors capture how a compound reshapes the organization of phenotypic state space rather than how it perturbs only one cellular state, potentially providing greater sensitivity for mechanism-of-action determination and compound prioritization.^18,19^

As a first demonstration of this concept, we plated MDA-MB-231 cells atop three calibrated RGD surfaces in a 96 well plate format. Two well-characterized actin regulatory inhibitors, CK-666, an inhibitor of the Arp2/3 complex, and SMIFH2, a widely used inhibitor of formin-mediated actin assembly, were selected as model compounds because they perturb distinct components of actin network remodeling while producing partially overlapping effects on cell morphology and motility.^20–22^ High vacuum, Au thin film deposition, robotic cell plating and compound delivery, and high-throughput imaging were integrated into a workflow compatible with industrial screening platforms, allowing SE-HCI to be incorporated upstream of established endpoint assays such as Cell Painting. In this work we focus primarily on early time-series assessment and label-free HCI methods, motivated by advances in longitudinal and augmented imaging^23–28^, and conclude with the more conventional staining of fixed cells. We show using only 5 morphological features, that both surface induced phenotypes and treatment induced changes can be readily detected and uniquely tracked in time.

## 2. Materials and methods

### 2.1 Surface Fabrication and Functionalization

For the live cell *in vitro* studies, 20 nm Au thin films were deposited atop untreated glass bottom 96 well plates (CellVis, #P96-1.5H-N) by electron-beam evaporation as previously described.^13^ The gold film was thin enough to allow for fluorescent, bright field and phase gradient contrast microscopy techniques to be employed but thick enough for a continuous film to be formed on the glass substrate.

Following thin film deposition, the well plate surfaces were functionalized with a two component self-assembled monolayer (SAM) consisting of SH-(CH_2_)_11_-EG_5_-OH (SPO) and SH-(CH_2_)_11_-EG_6_-N_3_ (SPN) (Prochimia Surfaces Sp. #TH 001-m11.n5 (SPO), #TH 008-m11.n6 (SPN)). Wells were filled with 150 µL of a 0.5 mM ethanolic-based thiol solution, covered and incubated at room temperature for 18 hrs with SPO to SPN ratios of 25:1, 250:1, 2500:1 to vary the average ligand spacing.^13^ The ratios values were randomized by well plate column; the outermost wells of the plates were not utilized in this study to prevent confounding from evaporation. As a negative control for RGD surface functionalization, one column was prepared consisting of only SPO thiols. Upon completion, plates were washed with ethanol and modified Dulbecco’s phosphate buffered saline (DPBS, Thermo, #28344). For click-chemistry-based ligand functionalization, RGD-based peptide Cyclo(RGD-D-Phe-Lys(DBCO_PEG6)) (CPC Scientific, cRGD-DBCO #957453) was reconstituted in DPBS to a 0.1 mg/mL solution and applied to the well plate (200 µL/well) using a Gilson PIPETMAX liquid handling robot. The plates were incubated at 37°C for 2 hours after which unreacted cRGD-DBCO was washed with DPBS (**Fig. 1**).

**Fig 1.**
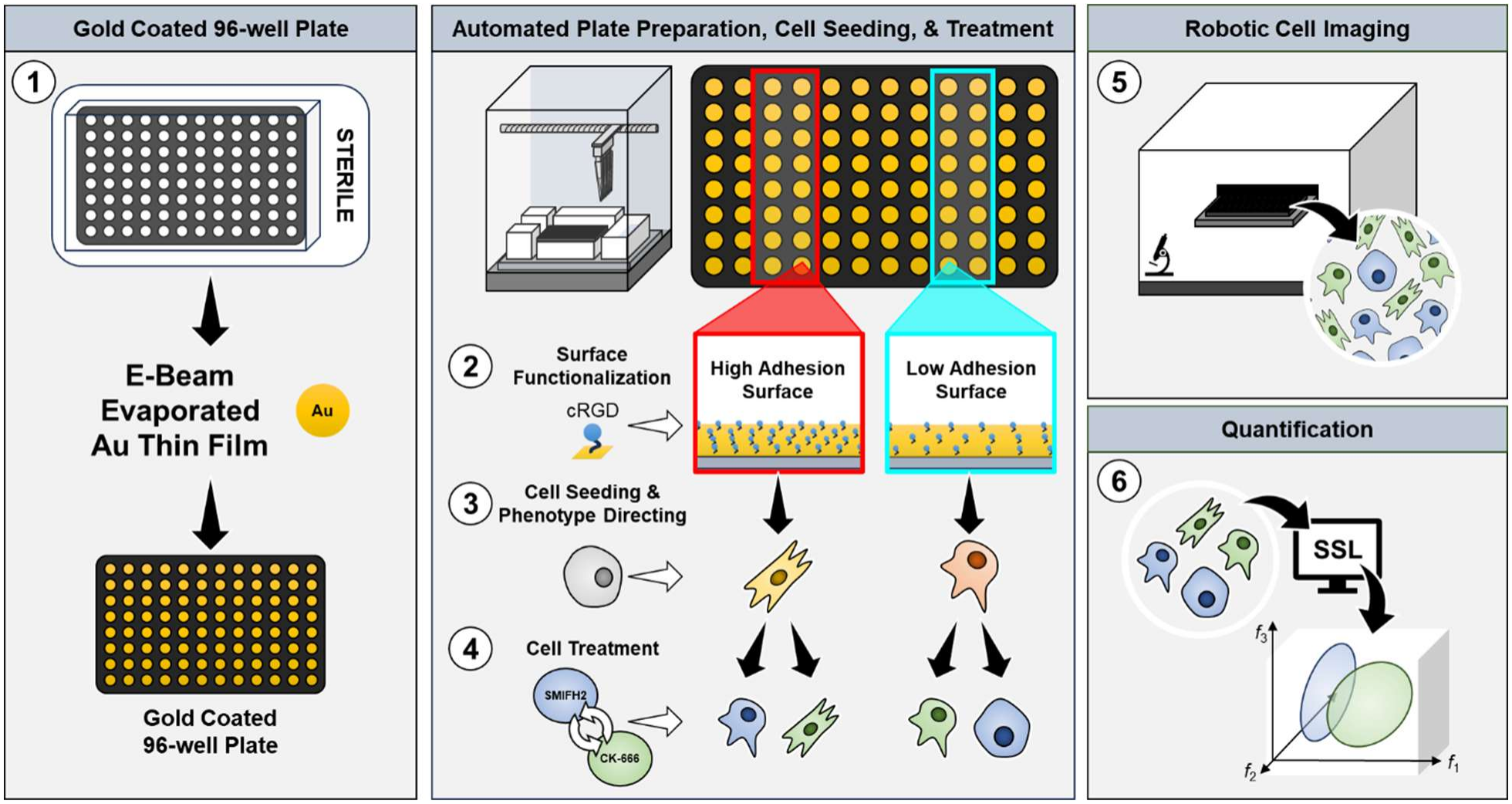
Workflow for Surface-Enhanced High Content Imaging. (1) 96-well plate is coated with a gold thin film for functionalization via electron beam evaporation. (2-4) Automated liquid handler is used to (2) functionalize the surface with cRGD, (3) seed cells for phenotype directing, and (4) treat cells with desired compounds. (5) Robotic microscope used for live cell, high throughput plate imaging. (6) Segmentation of high contrast imagery using self-supervised machine learning (SSL).

To ensure reproducible cRGD surface activity, a surface plasmon resonance (Cytiva 8K) concurrent control utilizing recombinant human α_V_β_3_ integrins as the analyte (R&D Systems, #3050-AV-050) was employed as previously described.^17^

### 2.2 Cell Plating and Chemical Treatment

MDA-MB-231 cells (ATCC, #HTB-26) were cultured in DMEM supplemented with 10% fetal bovine serum (ATCC) and maintained at 37°C and 5% CO_2_. Prior to seeding, cells were harvested in their logarithmic growth phase and trypsinized by adding 1 mL of trypsin-EDTA (ATCC) at 37°C for 3-4 min before the addition of DMEM (Supplementary Table 1). The cells were spun down at 125 × g for 6 min and the pellet re-suspended in 5 mL DMEM (no serum). Cells were spun down again to thoroughly eliminate all trypsin and serum components and re-suspended in serum-free media to a concentration of ∼4x10^5^ cells/mL.

The wells were washed of DPBS with DMEM and the cells seeded at 5 µL of cell solution per well using the PIPETMAX robot to achieve cell densities of approximately 20-30 cells per field of view (20X objective). An initial 1.5 hr image-based cell screen in a Zeiss Cell Discoverer 7 was employed to confirm cell spreading and adhesion varied as a function of RGD surface functionalization, after which the PIPETMAX was employed to add the chemical treatments of 20 µM SMIFH2 (Abcam, #AB218296) and 50 µM CK666 (Millipore-Sigma, #SML0006). The DMSO level in treated and vehicle control wells was 0.1% and the wells were randomized by well plate column. DPBS, DMEM and treatment solutions were filter sterilized.

### 2.3 Live Cell Label Free Microscopy

Automated live cell imaging was performed using phase gradient contrast (PGC) imaging with a 20X, 0.95 numerical aperture objective (Zeiss, Cell Discoverer 7). A heated stage and temperature-controlled enclosure held the stage temperature at 37.0 ± 0.04°C (Zeiss). Humidity and CO2 were regulated at 98% and 5%, respectively. Time-lapse, live-cell microscopy was performed every 10 minutes with one image per well. An IR-LED centered at 725 nm and 175 ms CMOS camera exposure time were employed to minimize light exposure and phototoxicity.

### 2.4 Fixed Cell Fluorescence Microscopy

Cells passaged using trypsin-EDTA and DMEM (10% FBS) were centrifuged twice to remove the complete media and resuspend in serum-free DMEM. Cells were then seeded on a 24-well glass-bottom plate (MatTek, P24G-1.5−13-F) with functionalized RGD surfaces and incubated for 2.5 hours at 37°C and 5% CO_2_. At that time, ¼ of the media in the wells were removed and replaced with media containing DMSO, SMIFH2, or CK-666. Cells were incubated for 2 hours before they were rinsed 3 times with PBS++ and fixed with 4% paraformaldehyde for 20 minutes. After fixation, the cells were rinsed with PBS++ 3 times before treatment with 0.1% Triton-X for 10 minutes for permeabilization. Following 3 rinses with PBS++, the cells were stained with 1:500 dilution of Alexa Fluor 555 phalloidin (Invitrogen, A30106) and DAPI NucBlue Fixed Cell Stain ReadyProbes (Invitrogen, R37606) at 2 drops/mL for 1 hour. Following staining, the cells were rinsed with PBS++ twice quickly, for 5 minutes twice, and for 10 minutes twice. Cells were then imaged using oil-immersion 63x objective on a Zeiss AxioObserver equipped with 385 nm and 567 nm LEDs. Epifluorescence microscopy images were processed using the Zeiss Deconvolution module.

### 2.5 Data Analysis

For the *in vitro* studies, an experimental unit (*N* = 1) was defined as the image field of view (FOV). One image was taken per well at each time point. This image was defined as a technical replicate and typically contained between 20 and 30 cells (See **Fig. 2**). Two batch replicates were conducted, defined as including a new cell passage as well as new well plates with fresh Au surface deposition and functionalization.

**Fig 2.**
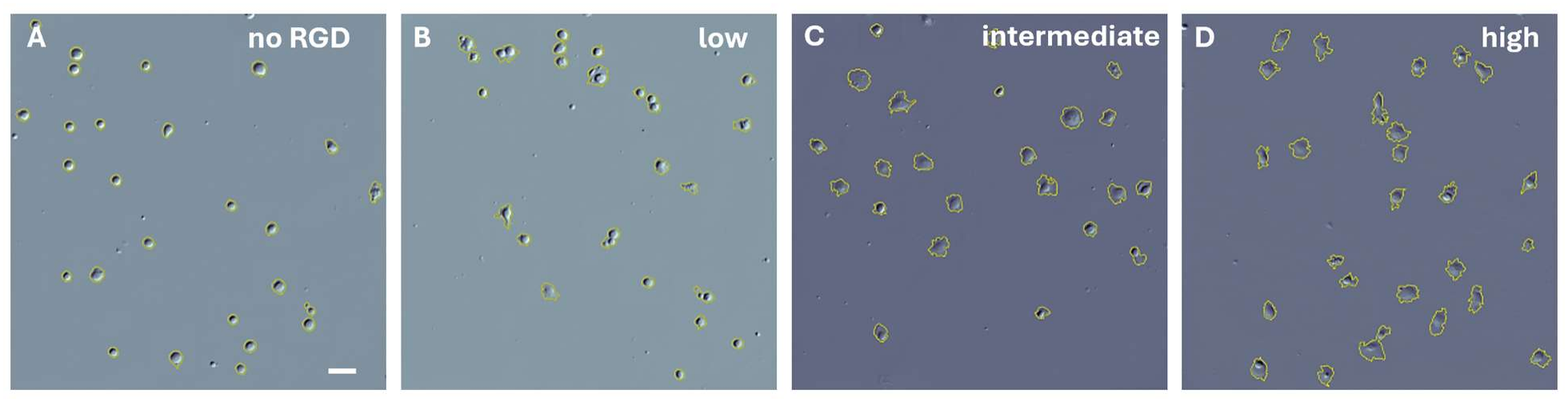
Label-free self-supervised segmentation reveals early surface-directed changes in cell morphology. Representative phase gradient contrast (PGC) images acquired 2 h after cell seeding on substrates presenting A) no RGD (100% SPO), (B) low RGD density (SPO:SPN = 2500:1), (C) intermediate RGD density (250:1), and (D) high RGD density (25:1). Yellow contours indicate cell boundaries identified using the previously described self-supervised machine-learning (SSL) segmentation algorithm.^29,30^ Thus, even at this early time point, increasing RGD surface density promotes progressively greater cell spreading and morphological diversity, demonstrating the ability of the engineered substrates to direct distinct phenotypic states prior to inhibitor treatment. Scale bar = 50 μm. Image contrast was enhanced uniformly for display.

To ensure objective live cell segmentation and analysis from the imagery, a completely automated self-supervised machine learning (SSL) algorithm was employed that required no curated training data or parameter tuning.^29,30^ For ease of analysis interpretability, we employed a small dimensional space consisting of five morphological features: segmented cell area, perimeter, circularity, solidity and maximum Feret distance. In label-free PGC imaging mode, the SSL segmentation algorithm occasionally classified visible surface imperfections in the glass-bottom wells as cells. These artifacts were identified by visual inspection in 25 of 192 wells, and the affected wells were excluded from subsequent analysis. PCA and Mahalanobis distances incorporating these five features were calculated after transforming each datum by subtracting the technical replicate mean and dividing by the control well standard deviation of the corresponding surface.^1^ For time course calculations, the data was averaged into one-hour blocks.

## 3. Results

### 3.1 Engineered RGD surfaces rapidly establish distinct phenotypic states

The central premise of SE-HCI is that the well surfaces can be engineered to direct adherent cells into distinct phenotypic states prior to chemical treatment. To investigate how rapidly these differences emerge, cells were seeded onto gold substrates presenting four well-defined adhesive conditions spanning no RGD (low adhesion surface) to high RGD surface density (high adhesion surface) and imaged using phase gradient contrast (PGC) microscopy (**Fig. 1**). Images were acquired during the 60-min imaging window, beginning 2 h after cell seeding. The RGD surface labels refer to the following mixed SAM functionalization ratios and estimated RGD-RGD mean distances^16^: no RGD: 100% SPO; low RGD surface density: SPO:SPN of 2500:1 (19 nm); intermediate RGD surface density: SPO:SPN of 250:1 (6 nm); high RGD surface density SPO:SPN of 25:1 (2 nm).

Representative images are shown in **Fig. 2**. Even within two hours of seeding, clear differences in cell morphology were apparent across the engineered surfaces. Cells cultured on the no-RGD surface remained predominantly rounded with minimal spreading, whereas increasing RGD density produced progressively greater cell spreading, changes in cell shape, and increased morphological heterogeneity. These observations are consistent with increasing integrin engagement and the subsequent activation of adhesion-dependent signaling pathways that regulate cytoskeletal organization.^13–15^

Cell boundaries were identified using our previously reported self-supervised machine learning (SSL) segmentation algorithm^30,31^, enabling quantitative extraction of label-free morphological features without the need for fluorescent staining. This approach preserves cell viability and permits continuous monitoring of phenotypic evolution. Previous studies have demonstrated that informative morphological signatures can be extracted from early Cell Painting time points^25^; however, those studies examined cells cultured on conventional tissue culture substrates. In contrast, the present work deliberately engineers the extracellular microenvironment to generate multiple phenotypic starting states prior to inhibitor exposure, providing an additional experimental dimension for downstream phenotypic analysis.

Having established that microwell plate engineered surfaces rapidly generate distinct morphological phenotypes, we next investigated how these phenotypes evolve over time in the absence of pharmacological perturbation.

### 3.2 Surface-directed phenotypes

The temporal evolution of each surface-directed phenotype was characterized as a reference measurement by imaging vehicle-treated cells (0.1% DMSO) repeatedly over a six-hour period following compound addition. Principal component analysis (PCA) of the extracted morphological features demonstrated that cells cultured on each engineered surface occupied distinct regions of the morphological state space (**Fig. 3A**). Separation among the phenotype centroids confirms that the engineered surfaces establish reproducible phenotypic states that remain distinguishable throughout the experimental time frame. Mahalanobis distances calculated relative to an early reference window revealed phenotype stability over the five-hour time window (**Fig. 3B**). In general, meaningful comparisons between inhibitor-treated and control populations require vehicle controls acquired at closely matched time points. The high-throughput, multiwell format employed here enables inhibitor-treated and control populations to be cultured in parallel, enabling temporal bias from baseline phenotype evolution to be accounted for if it arises.

**Fig 3.**
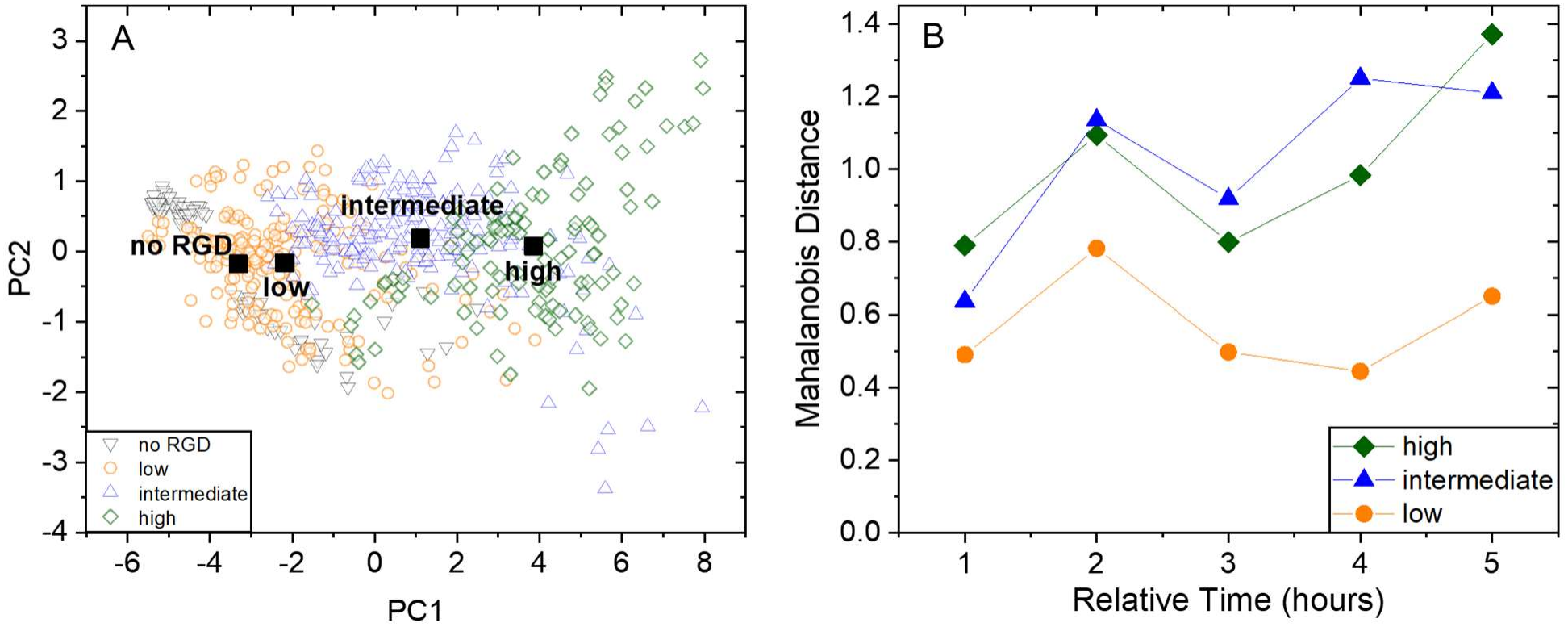
Surface-directed phenotypes generated by engineered RGD surfaces and their time dependence. A) Principal component analysis (PCA) plot of label-free morphological features measured during a 60-min imaging window beginning 2 h after cell seeding on substrates presenting no RGD (gray triangles) or low- (red circles), intermediate- (blue triangles), and high-density (green diamonds) RGD ligands. No inhibitor or DMSO was present in the wells at these time points. Each point represents the averaged cell feature vector in a single field of view, and the large black squares denote the centroid of each phenotype. The clear separation of the centroids demonstrates that varying RGD surface density reproducibly directs cells into distinct morphological phenotypic states prior to inhibitor treatment. B) Mahalanobis distance as calculated relative to the reference phenotype measured during the first 60-min imaging window beginning 1 h after addition of 0.1% DMSO. Relative time is defined as the elapsed time following the reference measurement. The time-dependent behavior of the vehicle controls provide the reference baseline against which inhibitor-induced perturbations are measured. The RGD surface labels refer to the following mixed SAM functionalization ratios: no RGD: 100% SPO; low RGD surface density: SPO:SPN of 2500:1; intermediate RGD surface density: SPO:SPN of 250:1; high RGD surface density SPO:SPN of 25:1.

### 3.3 Inhibitor responses depend on both engineered phenotype and elapsed time

Having established the baseline for the engineered phenotypes using vehicle controls, we next examined how two mechanistically distinct inhibitors perturbed these trajectories. SMIFH2 inhibits formin-mediated actin polymerization, whereas CK666 inhibits the Arp2/3 complex. Both compounds disrupt actin dynamics but through different molecular mechanisms.

PCA analysis performed using a common feature space revealed that the response to each inhibitor depended on the initial surface-directed phenotype (**Fig. 4A, C**). For both compounds, the centroid of each phenotype shifted following inhibitor treatment; however, both the magnitude and direction of these shifts varied across the engineered RGD surfaces. Thus, a single inhibitor produced multiple phenotype-specific responses rather than a single global morphological signature. Univariate ANOVA analysis of high load features (*e*.*g*. area, circularity) demonstrated that the inhibitor treatment effects were highly significant, independent of batch and surface effects (**Supplementary Figs. 1 and 2**).

**Fig 4.**
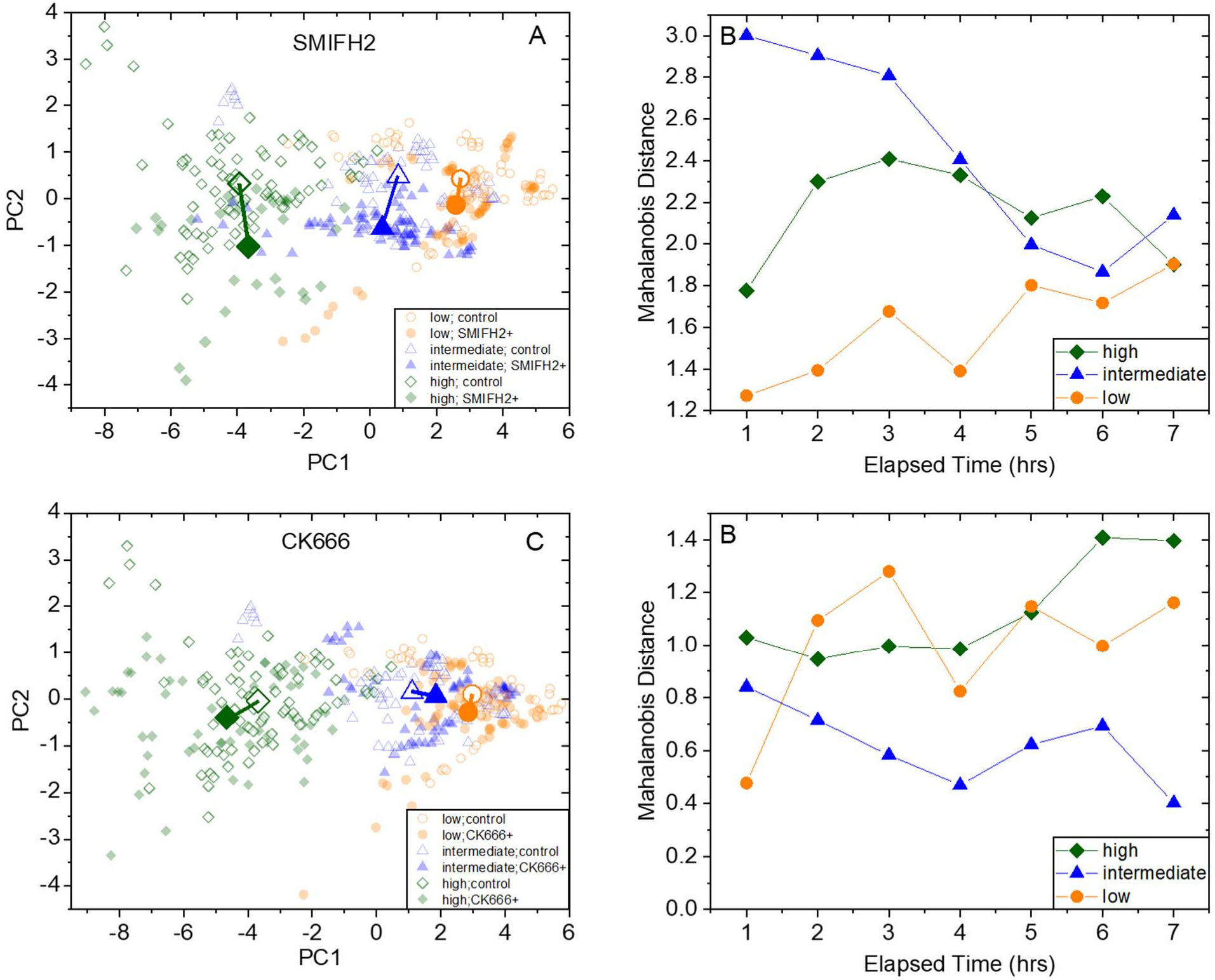
Surface-directed phenotypes reveal phenotype-dependent responses to cytoskeletal inhibitors. (A) Representative principal component analysis (PCA) plot of morphological features measured on cells cultured on low-, intermediate-, and high-adhesion surfaces in the absence and presence of the formin inhibitor SMIFH2. Vehicle controls are shown as open symbols and inhibitor-treated cells as filled symbols. low-, intermediate-, and high-adhesion phenotypes are represented by red circles, blue triangles, and green diamonds, respectively. Large symbols denote the centroids of each population, and lines indicate the displacement of the centroid following inhibitor treatment, illustrating the phenotype-specific response to SMIFH2. PCA was performed using data acquired during the fifth hour after inhibitor addition. (B) Mahalanobis distance between inhibitor-treated and corresponding vehicle-control populations as a function of elapsed time following SMIFH2 addition for each RGD surface. Differences in both the magnitude and temporal evolution of the response demonstrate that inhibitor sensitivity depends on the initial surface-directed phenotype. (C) Representative PCA analysis plot for cells treated with the Arp2/3 inhibitor CK666 using the same surface conditions and plotting conventions as in (A). Centroid displacements again reveal distinct phenotype-dependent responses to inhibitor treatment. (D) Mahalanobis distance between CK666-treated and corresponding vehicle-control populations as a function of elapsed time for each RGD surface. The temporal response profiles differ substantially from those observed for SMIFH2, demonstrating that both the magnitude, direction and kinetics of drug-induced morphological phenotypic changes depend on the combination of inhibitor mechanism of action and surface-directed phenotype. The RGD surface labels refer to the following mixed SAM functionalization ratios: low RGD surface density: SPO:SPN of 2500:1; intermediate RGD surface density: SPO:SPN of 250:1; high RGD surface density SPO:SPN of 25:1. SMIFH2 and CK666 concentrations were 20 uM and 50 uM, respectively.

The temporal evolution of these responses was quantified using the Mahalanobis distance between inhibitor-treated populations and their corresponding vehicle controls (**Fig. 4B,D**). Distinct temporal response profiles were observed for the directed phenotypes. For example, SMIFH2 produced the largest time-dependent Mahalanobis shift on the intermediate-RGD phenotype, exhibiting a monotonically reduced distance over the first six hours, whereas the low-RGD phenotype exhibited a smaller but progressively increasing response over that time. Relative to SMIFH2, CK666 displayed little to no temporal dependencies. These results demonstrate that the inhibitor effect size can be both a function of the directed phenotype and its time dependence.

The important insight is that each compound generates a family of phenotype-dependent responses whose magnitude, direction, and temporal evolution vary across the engineered phenotype landscape. By intentionally sampling multiple phenotypic states in parallel, SE-HCI increases the information available for quantitative comparison of compound responses beyond that obtainable from conventional single-phenotype high-content imaging.

While this new platform is rich with label-free and temporal data, it can still be utilized as an end-point assay that is compatible with fluorescent labeling (*e*.*g*. Cell Painting). Cells seeded on gold-coated and functionalized surfaces were fixed and stained for phalloidin and DAPI. Representative images of the phalloidin staining for F-actin are shown in **Fig. 5**, with composite images for phalloidin and DAPI shown in **Supplemental Fig. 3**. The results of the fluorescent staining are consistent with the observations in the label-free segmentation, with the increased spreading of cells on the surfaces with high RGD density and the predominate rounding of cells on the low density RGD surfaces. This allows for the corroboration of the label-free data with a snapshot of what is happening inside the cell. Most notably is the rounding of the cells on high RGD density surfaces treated with SMIFH2, where we observe the lack of stress fiber formation in comparison to CK-666 and DMSO-treated cells on the same surface (**Fig. 5A**).

**Fig 5.**
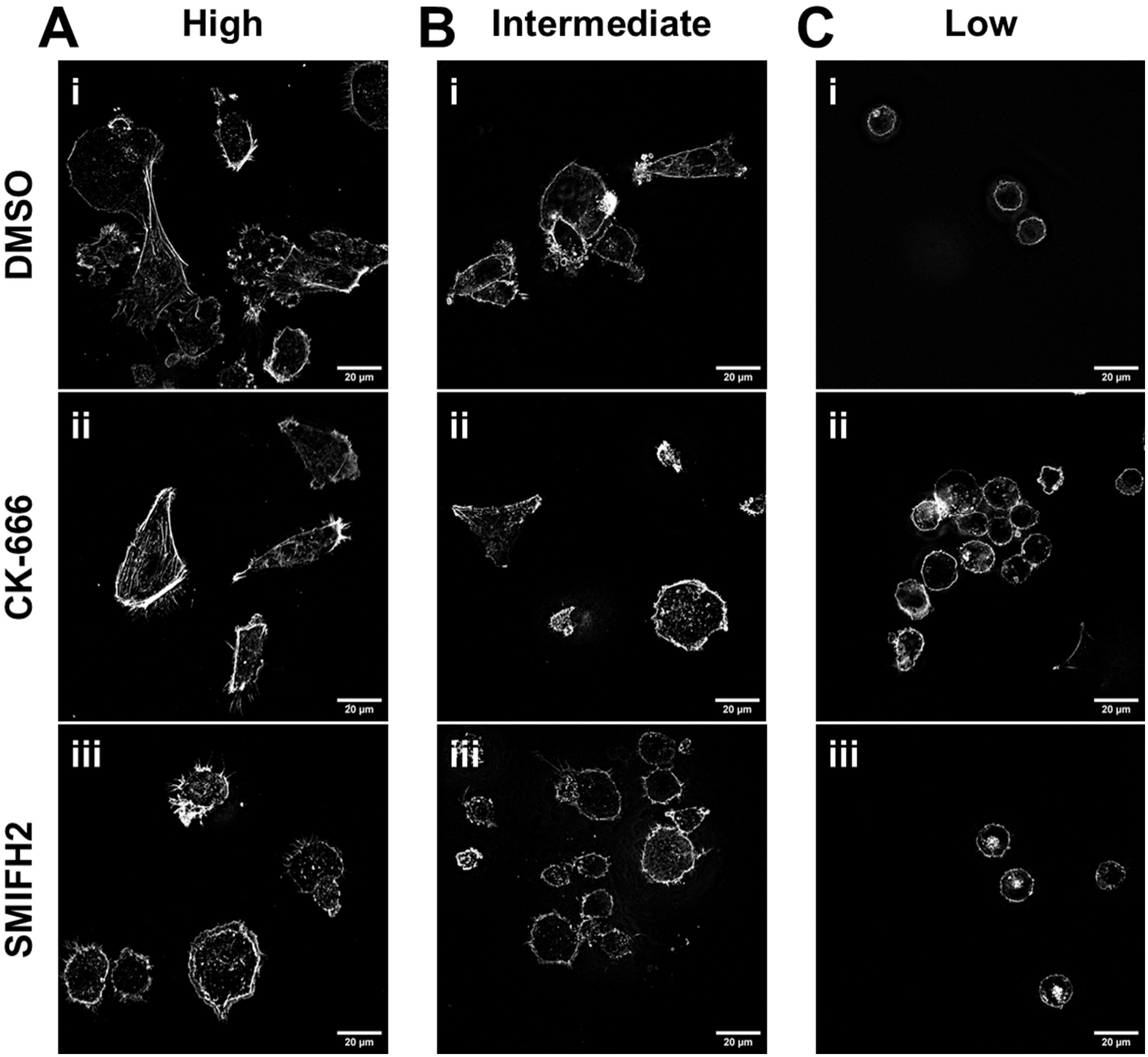
Fluorescence staining illustrates phenotypic-dependent response to cytoskeletal inhibitors. (A-C) Representative fluorescence images for each surface after inhibitor treatment stained for F-actin via phalloidin (grayscale). (A) Cells on substrate with high-density RGD ligands (25:1) treated with (i) DMSO, (ii) CK-666, or (iii) SMIFH2. (B) Cells on substrate with intermediate-density RGD ligands (250:1) treated with (i) DMSO, (ii) CK-666, or (iii) SMIFH2. (C) Cells on substrate with low-density RGD ligands (2500:1) treated with (i) DMSO, (ii) CK-666, or (iii) SMIFH2. Scale bar represents 20 μm. SMIFH2 and CK666 concentrations were 20 uM and 50 uM, respectively.

## 4. Discussion

SE-HCI increases information content by measuring features across engineered, physically relevant cellular phenotypes. A variety of phenotypic screening strategies have sought to increase biological diversity by exposing cells to cytokines, growth factors, receptor ligands, or other genetic knockdown/knockout approaches prior to compound screening.^32,33^ While these approaches can generate a broader range of cellular states, the perturbing agents themselves can engage complex and interacting signaling networks and therefore become additional experimental variables whose interactions with the compound of interest may be difficult to disentangle.^34–36^ In contrast, SE-HCI engineers phenotype through the surface interface. By varying adhesive boundary conditions rather than introducing additional intracellular perturbagens, phenotype diversity is generated without requiring a media-based additive. The resulting phenotypic differences arise from controlled cell-substrate interactions and can therefore be interpreted without the additional confounding effects associated with simultaneous intracellular stimulation.

Conventional high-content imaging represents a compound by measuring changes in a high-dimensional feature vector extracted from cells occupying a single experimental phenotype. Although this strategy has proven remarkably successful, the available information is fundamentally constrained by the phenotypic state from which those measurements are obtained. The central concept introduced by SE-HCI is that phenotype itself can become an experimental variable. By deliberately directing cells into multiple, well-defined phenotypic states prior to drug exposure, the response to a compound is no longer represented by a single point in feature space but by a collection of responses distributed throughout an engineered phenotype state space.

This shift fundamentally changes the types of information available for analysis. In conventional HCI, morphological features such as cell area, texture, or organelle organization describe variation within a single phenotype. In SE-HCI, additional descriptors arise from the geometric relationships among phenotypes themselves. Distances between phenotype centroids, directions of drug-induced displacement vectors, temporal trajectories and changes in covariance structure become measurable quantities that characterize compound activity. These higher-order descriptors are inaccessible in conventional single-phenotype assays.

An important aspect of the present study is that these observations were obtained using only five label-free morphological features: projected cell area, perimeter, circularity, solidity, and maximum Feret diameter. These relatively simple geometric descriptors were selected to establish the fundamental principles underlying SE-HCI rather than to maximize classification performance. Despite this intentionally restricted feature set, engineered phenotype state space was sufficient to reveal clear surface-dependent differences in baseline morphology, distinct temporal trajectories, and phenotype-dependent responses to two mechanistically different actin inhibitors.

This observation has important implications for future development of the platform. The phenotype state space explored in this study represents only a small subset of the information potentially available to SE-HCI. Numerous additional label-free descriptors - including shape factors, texture statistics, and cell dynamics could be incorporated to substantially increase the dimensionality of the state space. Likewise, fluorescence-based measurements from Cell Painting or related multiplexed assays could be integrated directly into the same analytical framework, combining rich intracellular molecular information with the extracellular phenotype engineering demonstrated here. SE-HCI should therefore be viewed as complementary to existing high-content imaging methodologies.

The temporal measurements presented here also highlight an important experimental consideration. Surface-directed phenotypes are not static but evolve continuously following cell attachment. Consequently, meaningful interpretation of drug-induced responses requires comparison with vehicle controls acquired at closely matched time points. This observation underscores the value of automated multiwell imaging platforms capable of acquiring control and treated populations in parallel, ensuring that drug-induced perturbations are distinguished from the intrinsic temporal evolution of the underlying phenotype.

Although this proof-of-concept study focused on a single cell line and one surface conjugated ligand, the underlying concept is considerably more general. Phenotype engineering could be achieved through numerous surface conjugated ligands and their combinations. Similarly, the analytical framework is independent of the specific dimensionality-reduction method employed. While PCA was used here for visualization, other manifold-learning approaches or nonlinear embeddings may prove advantageous as the complexity of the phenotype state space increases.

More broadly, SE-HCI suggests a conceptual shift in how image-based phenotypic screening can be performed. Rather than asking how a drug affects a single experimentally accessible phenotype, the approach asks how that response changes across a controlled landscape of engineered, physically relevant phenotypes. We propose that this phenotype-dependent response landscape constitutes a richer representation of compound activity than measurements obtained from any single cellular state alone.

## 5. Conclusion

Together, these results demonstrate that engineering multiple starting phenotypes transforms a single drug response into a family of phenotype-specific responses, providing substantially richer geometric information than is available from conventional single-phenotype high-content imaging. Rather than replacing existing high-content methodologies, SE-HCI complements them by introducing engineered phenotype as an additional experimental axis alongside dose, time, and cell type. This expansion transforms conventional high-dimensional morphological feature spaces into higher-order phenotype landscapes, enabling quantitative analysis of the geometric relationships among phenotypic states in addition to the cellular features measured within each state. The resulting increase in information content provides new opportunities for mechanism-of-action determination, compound prioritization, and prediction of therapeutic efficacy.

## Funding

V.K.L. gratefully acknowledges support from the National Research Council Research Associateship Program and the Jerome and Isabella Karle Distinguished Scholar Fellowship Program. L.I.K gratefully acknowledges support from the American Society for Engineering Education Postdoctoral Fellowship & the National Research Council Research Associateship Program. Funding for this project was provided by the Office of the Undersecretary of Defense through the Tri-Service Biotechnology for a resilient supply chain (T-BRSC) Program and Office of Naval Research through the Naval Research Laboratory’s Basic Research Program. This project was supported in part by an appointment to the NRC Research Associateship Program at the Naval Research Laboratory, administered by the Fellowships Office of the National Academies of Sciences, Engineering, and Medicine.

## CRediT authorship contribution statement

**Van K. Lam:** Writing – review & editing, Methodology, Investigation, Visualization, Data curation, Software, Methodology, Investigation. **Logan Kaler:** Writing – review & editing, Methodology, Investigation, Visualization, Software. **Michael Robitaille:** Writing – review & editing, Methodology, Investigation. **Jeff Byers:** Writing – review & editing, Visualization, Software, Formal Analysis. **Joseph Christodoulides:** Writing – review & editing, Investigation. **Marc Raphael:** Writing – original draft, Writing – review & editing, Conceptualization, Methodology, Investigation, Visualization, Data curation, Software, Formal Analysis, Funding Acquisition.

## Declaration of competing interests

The authors declare that they have no known competing financial interests or personal relationships that could have appeared to influence the work reported in this paper.

## Supplementary materials

Supplementary material associated with this article can be found, in the online version,

## Declaration of generative AI and AI-assisted technologies in the manuscript preparation process

During the preparation of this work, the author(s) used ChatGPT (OpenAI) and Google Gemini in order to improve the readability, clarity, and language of the manuscript. After using these tools/services, the author(s) reviewed and edited the content as needed and take(s) full responsibility for the content of the published article.

## Notes

### Competing Interest Statement

The authors have declared no competing interest.

