## Supplemental Material for "Surface Enhanced High Content Imaging: Added Insights from Directed Cell Phenotyping"

### Title

| Information | Details | Supplier Details (If Applicable) |
| --- | --- | --- |
| **CELL CULTURE** | | |
| Type of Culture | Continuous cell line | |
| Cell/tissue type | Breast; Mammary gland | |
| Morphology | Epithelial | |
| Species | *Homo sapiens* | |
| Origin | White, aneuploid female (51 years) with chromosome counts near triploid. | |
| Description | Highly aggressive, invasive, and poorly differentiated triple-negative breast cancer cell line | |
| Relevant SOPs/Guidelines | Handle in Biosafety Cabinet | |
| Use | Live Cell Microscopy | |
| **GROWTH MEDIUM** | | |
| Catalog / Product No. | MDA-MB-231; ATCC HTB-26 Lot# 70061671 | ATCC, Manassas, VA, USA |
| Basic Culture Medium | DMEM; ATCC 30-2002 Lot# 80917245 | ATCC, Manassas, VA, USA |
| Serum | 10% Fetal Bovine Serum (FBS); ATCC 30-2020 Lot# 80322500 | ATCC, Manassas, VA, USA |
| Antibiotics | none | |
| Additives (Phenol Red, etc.) | Stock DMEM contains phenol red | |
| **GROWTH CONDITIONS** | | |
| Maintenance Conditions | 37 $^{o}C$, 5% $CO_2$ in air | |
| Complete Medium | Basic Culture Medium + Serum (see above) | |
| Frequency of Medium Change | First day after thaw, then every 2-3 days, and at time of passaging | |
| Culture Flask for Stock Cells | 25 cm2 angle-necked tissue culture flasks (T25); Corning 3289 | Corning, Corning, NY, USA |
| Culture Plate for Test | Cellvis glass-bottom 96-well | Cellvis, Mountain View, CA, USA |
| Culture Well Inserts | Not Used | |
| Surface Coating | As received | |
| **HANDLING & PASSAGING** | | |
| Subculture Frequency | 80-90% confluent | |
| Subculture Split Ratio | 1:2 or 1:4 recommended (see comments) | |
| Detachment Solution | 0.25% Trypsin/EDTA; Gibco 25200-056 Lot# 2458323 | Gibco, Grand Island, NY, USA |
| Usable Passage Range | Below 60 | |
| Passage Number at Use | 0 (Passage # increases when trypsinized) | |
| Storage Conditions | Stock cells in liquid nitrogen vapor in DMEM with 10% FBS and 5% DMSO | |
| **QUALITY CONTROL** | | |
| Passage Number at Receipt | 35 (Ampule Passage Number from ATCC) | |
| Mycoplasma Tests* | Not Detected (from ATCC) | |
| Commonly Misidentified Lines | No | https://iclac.org/ |
| **ADDITIONAL INFORMATION** | | |
| References | ATCC Handling Procedures (HTB-26) | |

**Supplementary Table 1.** Cell Culture Details

| Inhibitor | Batch F | Batch PR(>F) | Surface F | Surface PR(>F) | Treatment F | Treatment PR(>F) |
| --- | --- | --- | --- | --- | --- | --- |
| SMIFH2 | 8.8 | 3.20e-03 | 209.7 | 1.29e-62 | 56.6 | 3.66e-13 |
| CK-666 | 23.8 | 1.56e-06 | 258.3 | 6.44e-73 | 12.1 | 5.56e-04 |

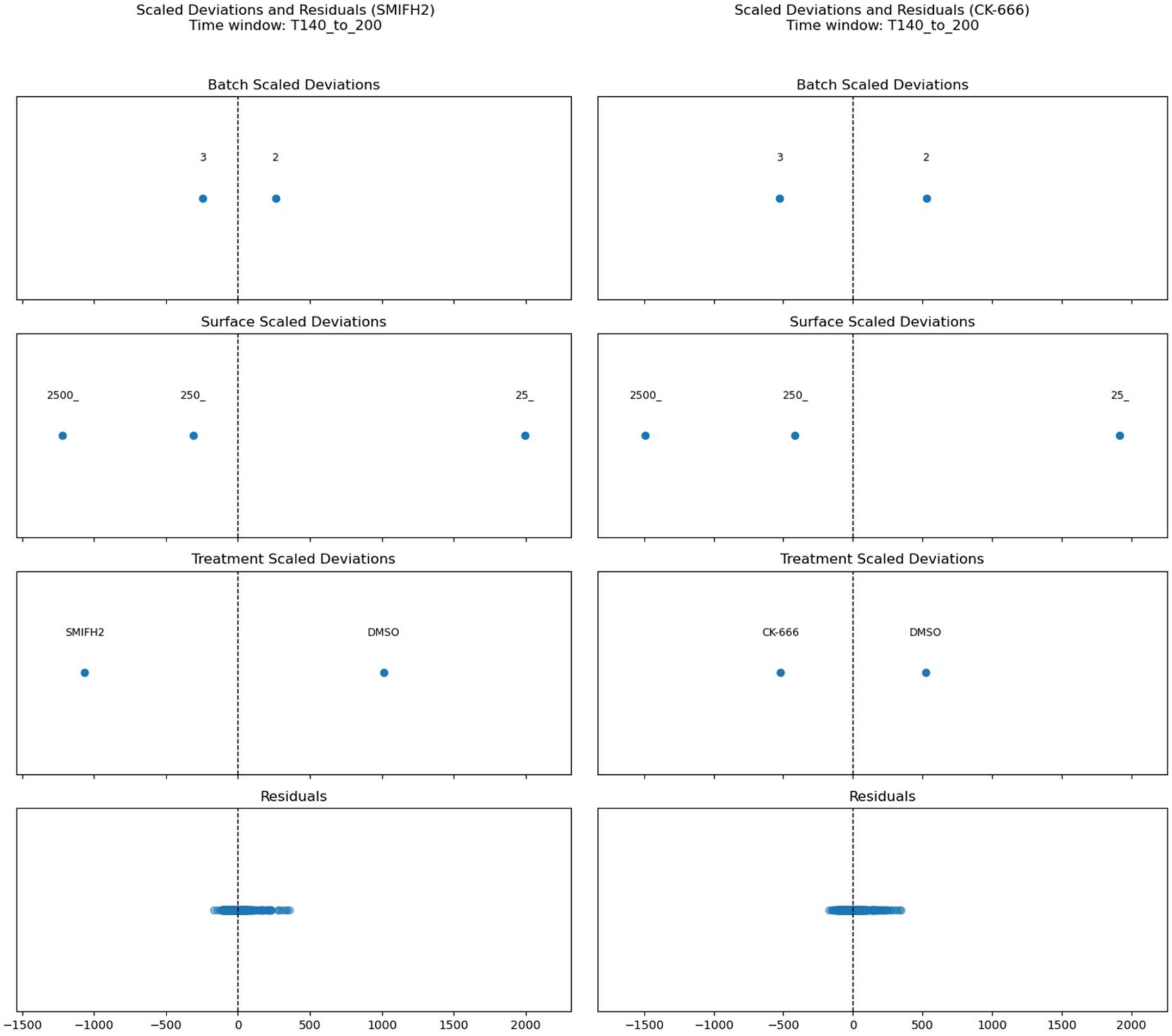


**Supplementary Figure 1. Type II ANOVA of batch, surface, and treatment effects for segmented area feature.** A three-factor Type II ANOVA was used to evaluate the effects of biological replicate (Batch), engineered surface (Surface), and treatment (Treatment) on the segmented area during the 140–200 min analysis window corresponding to Figure 4 in the main text. SMIFH2 and CK-666 were analyzed separately, with each inhibitor compared with its corresponding DMSO vehicle control. The table summarizes the F statistics and associated *p* values for each main effect. Batch, surface, and treatment were statistically significant for both inhibitors, with surface producing the largest F statistic in each analysis. Graphical ANOVA plots below the table show the scaled deviations associated with Batch, Surface, and Treatment, together with the residual distributions, for SMIFH2 (left) and CK-666 (right). Dashed vertical lines indicate zero deviation.

| Inhibitor | Batch F | Batch PR(>F) | Surface F | Surface PR(>F) | Treatment F | Treatment PR(>F) |
| --- | --- | --- | --- | --- | --- | --- |
| SMIFH2 | 35.5 | 5.80e-09 | 293.8 | 1.24e-78 | 17.8 | 3.10e-05 |
| CK-666 | 100.0 | 3.50e-21 | 426 | 3.86e-100 | 0.066 | 7.98e-01 |

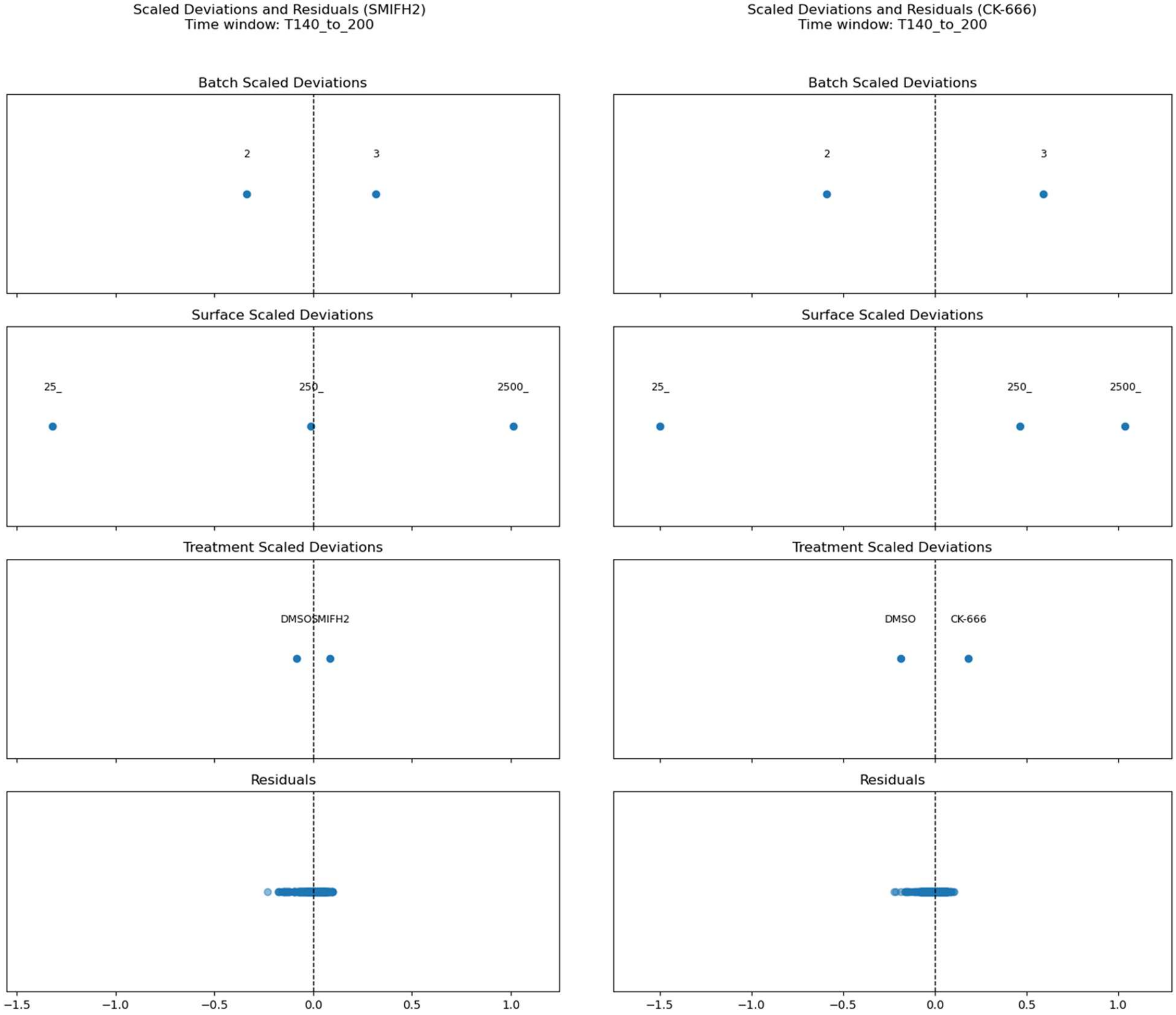


**Supplementary Figure 2. Type II ANOVA of batch, surface, and treatment effects for segmented circularity feature.** A three-factor Type II ANOVA was used to evaluate the effects of biological replicate (Batch), engineered surface (Surface), and treatment (Treatment) on the segmented circularity during the 140–200 min analysis window corresponding to Figure 4 in the main text. SMIFH2 and CK-666 were analyzed separately, with each inhibitor compared with its corresponding DMSO vehicle control. The table summarizes the F statistics and associated $p$ values for each main effect. Graphical ANOVA plots below the table show the scaled deviations associated with Batch, Surface, and Treatment, together with the residual distributions, for SMIFH2 (left) and CK-666 (right). Dashed vertical lines indicate zero deviation.

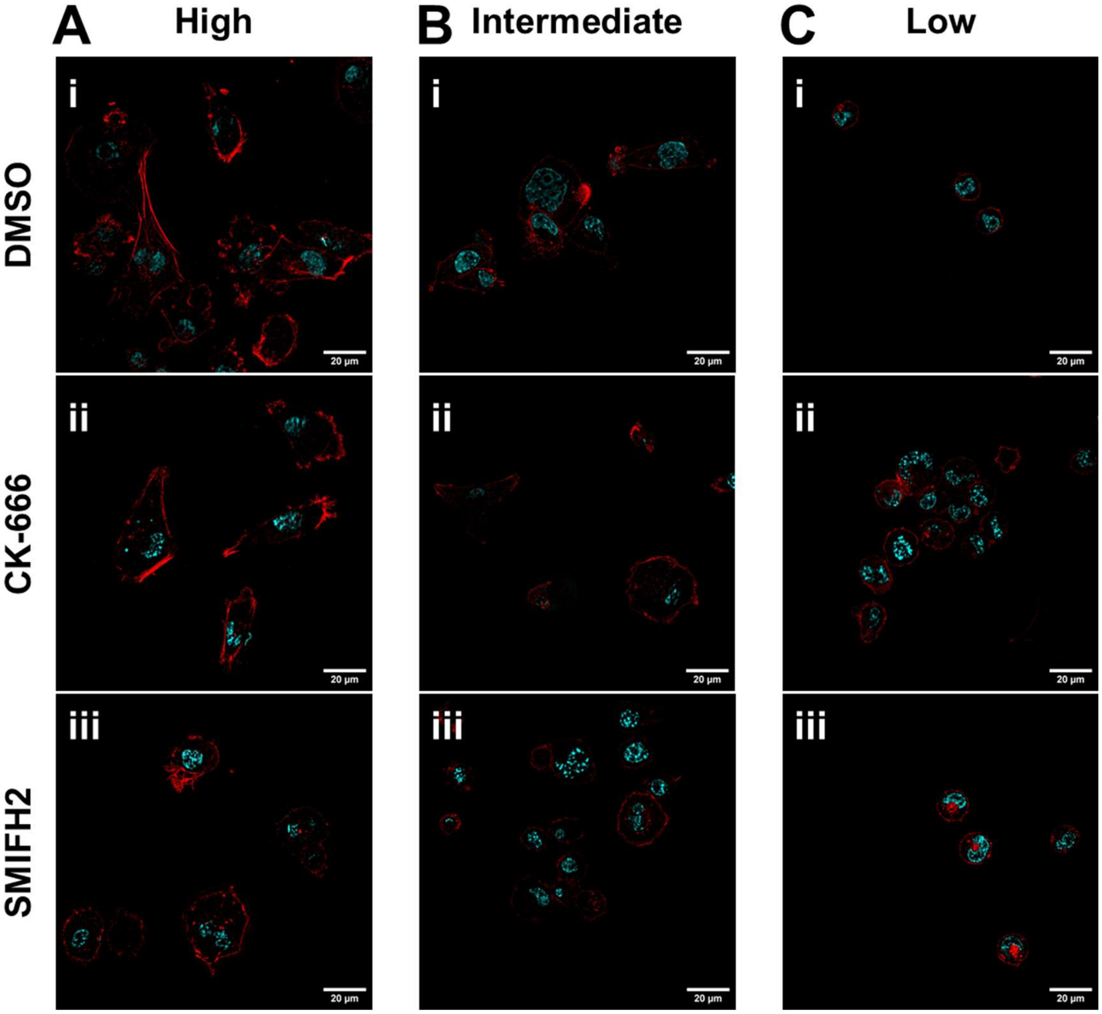


**Supplemental Figure 3**. **Immunofluorescence staining illustrates phenotypic-dependent response to cytoskeletal inhibitors**. (A-C) Representative immunofluorescence images for each surface after inhibitor treatment showing F-actin stained via phalloidin (red) and nucleic material stained via DAPI (cyan). (A) Cells on substrate with high-density RGD ligands (25:1) treated with (i) DMSO, (ii) CK-666, or (iii) SMIFH2. (B) Cells on substrate with intermediate-density RGD ligands (250:1) treated with (i) DMSO, (ii) CK-666, or (iii) SMIFH2. (C) Cells on substrate with low-density RGD ligands (2500:1) treated with (i) DMSO, (ii) CK-666, or (iii) SMIFH2. Scale bar represents 20 µm. SMIFH2 and CK666 concentrations were 20 uM and 50 uM, respectively.
